# Sperm DNA deamination and uracil base excision trigger early embryonic lethality in mice

**DOI:** 10.64898/2026.12.20.775606

**Authors:** Yaxi Wang, Cameron Durfee, Shuvro P. Nandi, Joshua Proehl, Xingyu Liu, Yufan Zhou, Yu-Hsiu T. Lin, Austyn Lucero, Qian Shi, Ezgi M. Aksu, Cathrine B. Vågbø, Hilde L. Nilsen, Emilia Barreto Duran, Michael A. Carpenter, Ludmil B. Alexandrov, Allen J. York, Reuben S. Harris

## Abstract

APOBEC enzymes catalyze DNA cytosine-to-uracil lesions and generate hallmark mutation signatures in viral and tumor genomes. These enzymes have also been harnessed for precision medicine. However, despite human health relevance, the potential impact of germline DNA deamination has yet to be studied. We show that human APOBEC3B expression in male mice causes sterility despite normal spermatogenesis, sperm motility, and in vitro fertilization (IVF). Mass spectrometry and duplex DNA sequencing demonstrate hyperuracilation of sperm DNA. IVF with sperm from APOBEC3B males and wildtype females yields embryos with paternal DNA breakage and developmental arrest at the 2- to 4-cell stage. Remarkably, parental uracil-DNA N-glycosylase (Ung)-knockout restores development, and surviving animals exhibit thousands of APOBEC signature mutations. Taken together, these findings show that Ung, while normally protective, can trigger uracil excision, DNA breakage, and early embryonic lethality. Our results uncover a novel DNA repair-mediated mechanism of infertility with potential implications for humans.

## INTRODUCTION

The integrity of the germline genome is essential for species survival and faithful transmission of genetic information across generations. DNA cytosine-to-uracil (C-to-U) deamination can occur spontaneously or be catalyzed by members of the APOBEC (apolipoprotein B mRNA editing catalytic polypeptide-like) family of cytidine deaminases.^1^ APOBEC enzymes preferentially target single-stranded DNA and function as key components of the innate antiviral defense system.^2^ However, aberrant activity of APOBEC enzymes, particularly APOBEC3B (A3B), is a prominent driver of mutagenesis in human cancers and gives rise to hallmark APOBEC single base substitution (SBS) mutational signatures SBS2 and SBS13, characterized predominantly by C-to-T and C-to-G substitutions, respectively, in TCW sequence contexts (W = A or T).^3–5^ Although APOBEC-induced mutagenesis has been characterized extensively in somatic tissues and tumors, far less is known about the consequences of excessive cytosine deamination in the germline and early embryonic development. This topic is additionally relevant because APOBEC-Cas9 complexes have been harnessed for cytosine base editing (CBE), a rapidly emerging technology with therapeutic applications in precision medicine.^6^

Uracil is not a canonical DNA base and its presence in genomic DNA is typically considered mutagenic or destabilizing.^7^ DNA uracil lesions are removed predominantly through uracil base excision repair (UBER), which is initiated mainly by uracil-DNA N-glycosylase (UNG), with additional contributions from other uracil-processing DNA glycosylases.^8–11^ UNG excises uracil to generate an apurinic/apyrimidinic (AP) site, which is subsequently processed by an AP endonuclease, a gap-filling DNA polymerase, and a ligase to restore DNA integrity. Under physiological conditions, UBER maintains genome stability by removing uracil misincorporated during DNA replication or uracil created as a result of spontaneous or APOBEC-catalyzed deamination.^12–14^ However, excision of large numbers of uracil moieties can generate potentially problematic DNA repair intermediates, including single-stranded breaks, which may collapse replication forks or be converted into double-stranded breaks.^15,16^ Thus, under conditions of excessive uracil burden, UBER has the potential to become deleterious rather than protective.^17,18^

The male germline may be particularly vulnerable to cytosine deamination because DNA lesions generated during spermatogenesis can persist into mature spermatozoa, which possess minimal DNA repair capacity.^19,20^ As a result, uracil lesions introduced by APOBEC activity may be carried into the zygote at fertilization. Following fertilization, the paternal genome undergoes rapid reprogramming and becomes subject to the maternal DNA repair machinery present in the oocyte.^21,22^ Early embryogenesis is highly sensitive to DNA damage, particularly during the onset of zygotic genome transcriptional activation (ZGA).^22,23^ Processing of excessive uracil lesions by maternal base excision repair factors, such as UNG, has the potential to trigger the conversion of inherited base damage into DNA strand breaks, compromise genome stability, and impact embryonic development. Given that sperm often contain DNA uracil lesions, understanding the consequences of uracil processing in infertility is of critical importance.^24^ Notably, baseline levels of spontaneous deamination and U misincorporation appear to be well tolerated, as *Ung*-null mice reproduce normally and have near-normal longevity.^25^ Despite the importance of safeguarding paternal genome integrity, the consequences of aberrant DNA cytosine deamination and post-fertilization uracil processing have yet to be investigated.

We recently reported human A3B-expressing mice that exhibit several notable phenotypes. First, these animals have accelerated rates of tumor development, and the resulting tumors exhibit a clear SBS2 APOBEC mutation signature.^26^ Second, DNA repair pathways play an essential role in APOBEC mutagenesis, as evidenced by adducting agents sensitizing the genome to A3B deamination and SBS2 accumulation through nucleotide excision repair.^27^ Third, human A3B-expressing male animals are completely infertile.^26,28^ Here, we investigate the molecular mechanism of A3B-induced male infertility and test the hypothesis that this phenotype results from excessive levels of uracil accumulation in sperm DNA. Direct quantification of uracil in sperm DNA by mass spectrometry, complemented by polymerase-selective duplex DNA sequencing, revealed elevated levels of uracil-containing DNA. IVF experiments showed increased paternal pronuclear DNA damage signaling and early embryonic death. Strikingly, a complete deficiency of Ung in both parents partially rescues fertility and results in progeny with markedly elevated burdens of A3B-associated mutations. These findings combine to show that sperm DNA uracils can become catastrophic post-fertilization by triggering paternal DNA breakage and early embryonic lethality through an Ung-dependent mechanism.

## RESULTS

### Human A3B causes male infertility in mice without overt defects in spermatogenesis

We recently reported the construction and functional validation of a CAG-promoter driven human A3B minigene inserted at the non-essential *Rosa26* locus of C57BL/6J mice (**Figure 1A**).^26^ Both male and female animals develop cancer at faster rates than wildtype (WT) animals through a mechanism requiring A3B catalytic activity.^26^ An additional surprising phenotype is male-specific infertility.^26^ Studies here were initiated to determine the underlying molecular mechanism.

**Figure 1.**
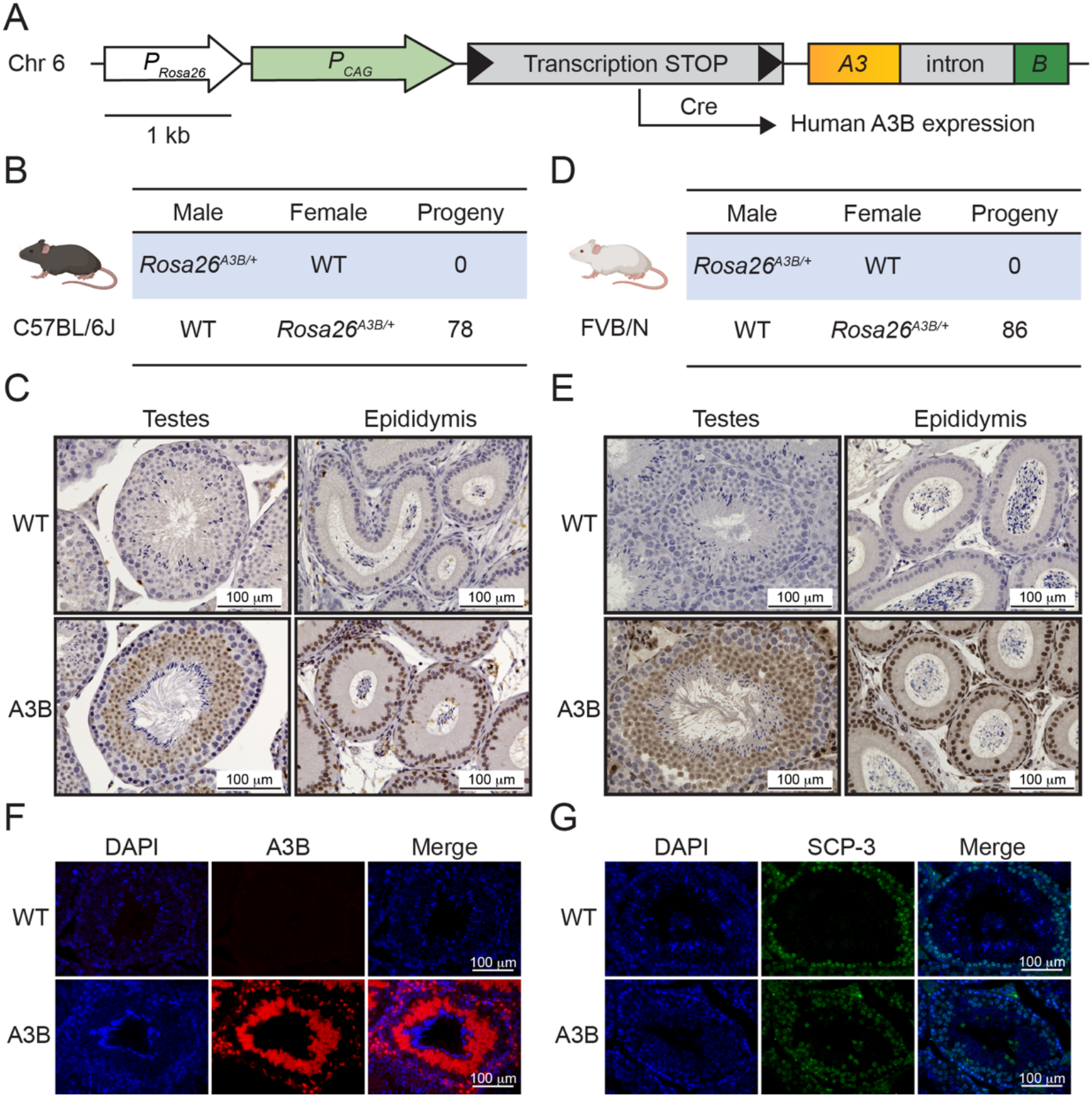
Human A3B causes male infertility without overt histological abnormalities. (**A**) Schematic of the conditional human *A3B* minigene inserted in murine *Rosa26* locus. Cre-mediated excision of the *loxP*-flanked transcription STOP cassette activates human *A3B* expression (scale = 1 kb). (**B**) Observed progeny numbers for the indicated C57BL/6J crosses. Data are from 9 litters generated by 3 breeder pairs per cross. (**C**) Anti-A3B IHC staining of testes and epididymis tissues from representative WT and human A3B-expressing C57BL/6J males. Images were acquired at 40x magnification (scale = 100 μm). (**D**) Observed progeny numbers for the indicated FVB/N crosses. Data are from 9 litters generated by 3 breeder pairs per cross. (**E**) Anti-A3B IHC staining of testes and epididymis tissues from representative WT and human A3B-expressing FVB/N males. Images were acquired at 40x magnification (scale = 100 μm). (**F** and **G**) Representative IF microscopy images showing human A3B and SCP-3 staining in testis sections from WT and human A3B-expressing C57BL/6J males. Images were acquired at 40x magnification (scale = 100 μm).

First, we repeated the original experiments by crossing C57BL/6J males expressing human A3B with WT females. Again, as in our original studies, multiple breeding attempts resulted in no progeny (**Figure 1B**). In comparison, WT C57BL/6J males crossed with human A3B-expressing females yielded normal litters. Despite this strong phenotype, histological analyses showed preserved testicular and epididymal architecture in A3B-expressing males, with organized seminiferous tubules and sperm present in the epididymis (**Figure 1C**). Apart from A3B protein expression detectable by immunohistochemistry (IHC), the histological appearance of the testes and epididymides of A3B-expressing males is indistinguishable from that of WT males.

Next, to extend these results to an independent mouse strain, CRISPR-directed homologous recombination was used to establish an FVB/N colony with a non-recombined human *A3B* minigene (**Figure 1A**). The integrated construct is identical to our original *A3B* minigene with a CAG promoter, a *loxP*-flanked transcriptional STOP cassette, and an intron-containing human *A3B* open reading frame. Whole-body expression was established by crossing these *Rosa26::CAG-LSL-A3Bi* mice with FVB/N *β-actin::Cre* animals. As expected, approximately half of the resulting progeny carried the Cre-recombined *A3B* minigene and expressed a wildtype human A3B enzyme. Similar to the C57BL/6J background, A3B-expressing FVB/N males produced no viable progeny when mated with WT females, whereas A3B-expressing females show normal fertility when mated with WT males (**Figure 1D**). IHC staining also confirmed A3B protein expression in testes germ cells and epididymal cells and, again, overall gonadal architecture and sperm production appeared unaffected by human A3B expression (**Figure 1E**).

Immunofluorescence (IF) microscopy further confirmed A3B nuclear localization within cells of the seminiferous tubules (**Figure 1F**). To further investigate the identity of the A3B-expressing cells, IF microscopy was done for SCP-3, a marker of meiotic spermatocytes (**Figure 1G**).^29^ A3B signal showed minimal overlap with the characteristic thread-like SCP-3 network, indicating that A3B and SCP-3 are largely expressed in distinct cell populations within seminiferous tubules. Instead, A3B immunoreactivity was observed primarily in adluminal germ cells with spermatid-like morphology, as well as in cells along the basal compartment of the seminiferous epithelium, potentially including Sertoli cells and spermatogonia.

Together, these results demonstrate that human A3B causes male-specific infertility in two independent murine genetic backgrounds, without overt disruption of testicular or epididymal architecture. These results also suggest that infertility may be due to DNA damage acquired during male germ cell development.

### A3B catalytic activity is required for male infertility

To determine whether A3B-induced male infertility requires DNA cytosine deaminase activity, additional C57BL/6J and FVB/N knock-in strains were used in which a catalytically inactive human *A3B-E255A* minigene is inserted at the *Rosa26* locus. This construct is identical to the wildtype *A3B* minigene described above, apart from a single mutation that changes the catalytic glutamate to alanine (E255A) and abolishes deaminase activity.^30–32^ As for the active *A3B* minigene lines, *Rosa26::CAG-LSL-A3Bi-E255A* mice were either crossed with CMV-Cre mice in C57BL/6J background or *β-actin::Cre* mice in FVB/N background to establish whole-body expression of the catalytically inactive A3B protein.

In the C57BL/6J background, males expressing wildtype A3B were completely infertile when mated with WT females, producing no viable offspring, but males expressing catalytically inactive A3B-E255A produced normal litters after mating with WT females (**Figure 2A**). Importantly, IHC analysis confirmed that the catalytically inactive A3B-E255A protein is expressed in the testes with a prominent nuclear localization and an overall pattern comparable to wildtype A3B (**Figure 2B**). Both A3B and A3B-E255A showed detectable immunoreactivity in germ cells within the seminiferous tubules, indicating that the fertility rescue in A3B-E255A males is unlikely to be due to loss of transgene expression or altered tissue localization. Similar results were obtained in the FVB/N background (**Figure 2C, D**). Together, these data demonstrate that male infertility is dependent on the catalytic activity of A3B rather than through a deaminase-independent effect of A3B protein expression. The restoration of fertility in males expressing catalytically inactive A3B-E255A indicates that cytosine deamination activity is required for the infertility phenotype, suggesting a model in which A3B-induced DNA editing during spermatogenesis may be responsible for the observed infertility phenotype (rather than non-catalytic activities such as high affinity ssDNA or RNA binding.^30,31^

**Figure 2.**
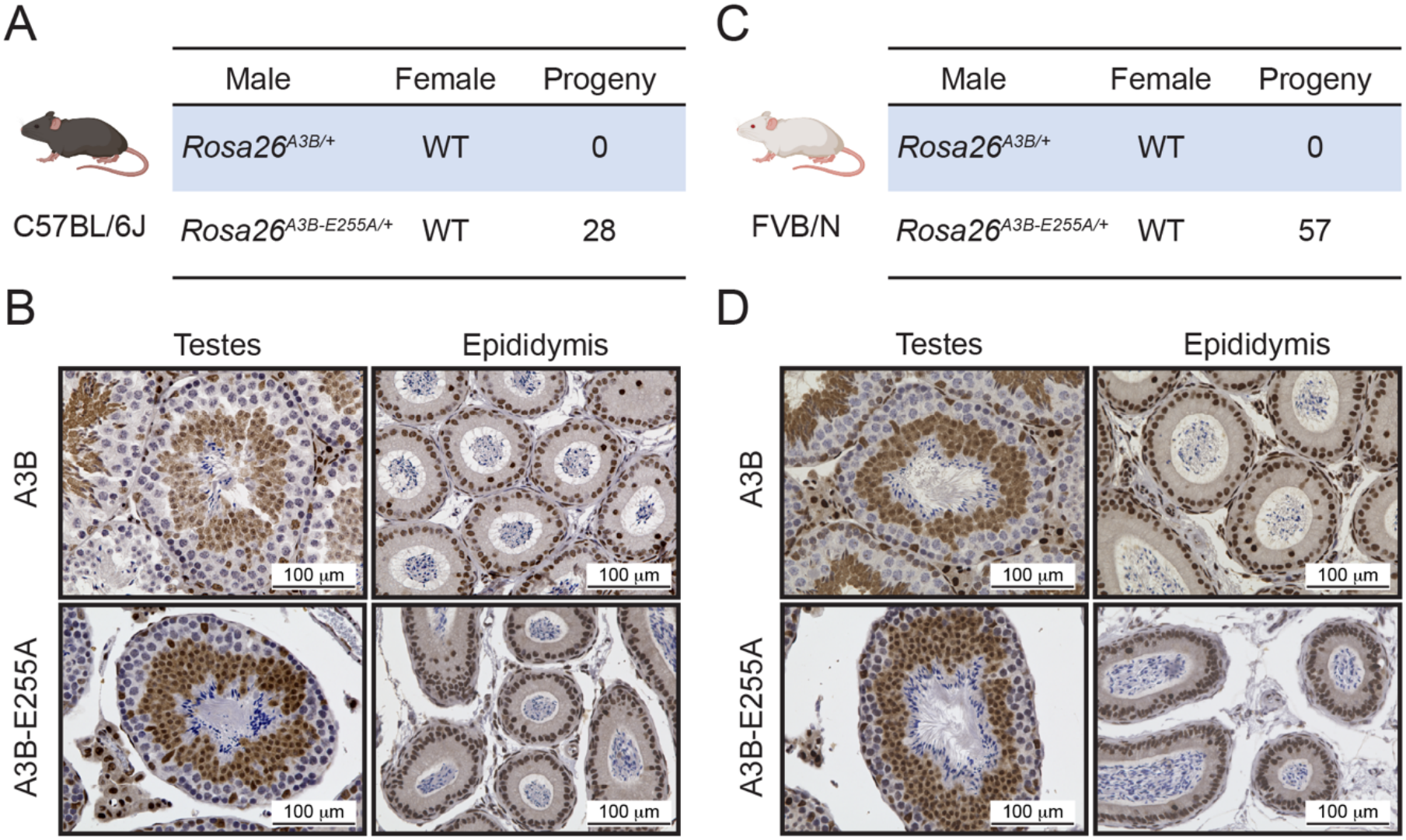
A3B catalytic activity is required for male infertility. (**A**) Observed progeny numbers for the indicated C57BL/6J crosses. Data are from 4 litters generated by 2 breeder pairs per cross. (**B**) Anti-A3B IHC staining of testes and epididymis tissues from WT, A3B, and A3B-E255A C57BL/6J males. Images were acquired at 40x magnification (scale = 100 μm). (**C**) Observed progeny numbers for the indicated FVB/N crosses. Data are from 6 litters generated by 3 breeder pairs per cross. (**D**) Anti-A3B IHC staining of testes and epididymis tissues from representative WT, A3B, and A3B-E255A FVB/N males. Images were acquired at 40x magnification (scale = 100 μm).

### Sperm DNA from human A3B-expressing mice is hyperuracilated

Spermatogenesis is a prolonged developmental process, requiring approximately 65 days for progression from a spermatogonial stem cell to mature sperm in humans and 34.5 days in mice.^33^ This extended developmental interval provides a substantial window during which DNA lesions generated in developing germ cells may be repaired or risk persisting in mature sperm. A3B immunoreactivity appears strongest at the spermatid stage of gametogenesis (**Figure 1C, E, F**), which is reported to have a limited capacity for DNA repair.^34–37^ As this stage directly precedes sperm production (**Figure 3A**), we first used mass spectrometry to directly quantify total deoxy-uracil (dU) levels in sperm DNA from A3B-expressing male mice. For comparison, genomic DNA was also prepared from sperm of WT littermates, and also from *Ung*-null males with and without human A3B expression.^25^ *Ung*-null groups were analyzed in parallel to address the possibility of uracil base excision repair counteracting at least a subset of A3B-catalyzed C-to-U deamination events during sperm development.

**Figure 3.**
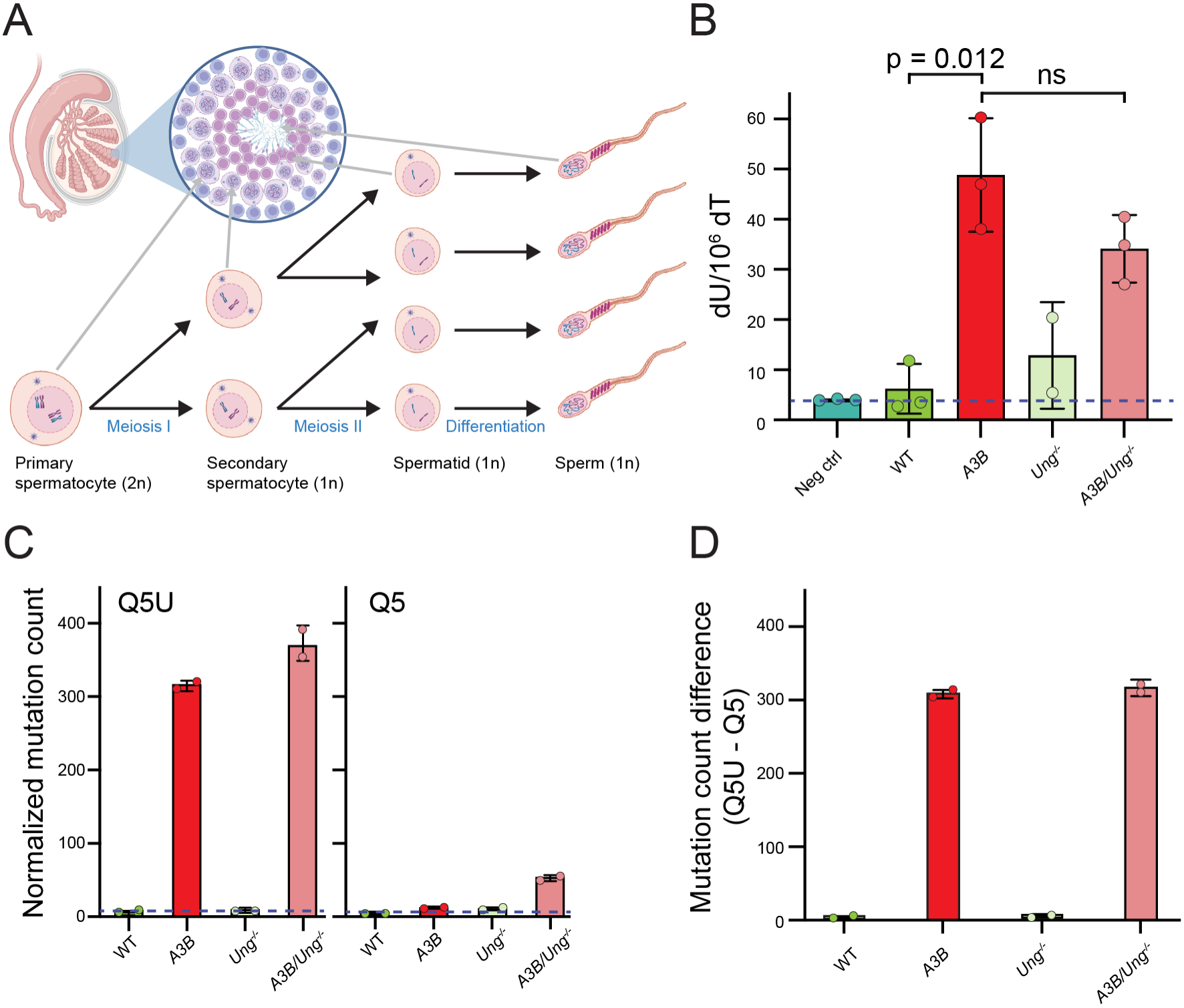
Sperm from human A3B-expressing males is hyperuracilated. (**A**) Schematic overview of male germ-cell development with major stages and locations indicated. (**B**) Mass spectrometry quantification of genomic dU levels in sperm DNA from the indicated genotypes (n = 2 for the *Ung^−/−^* group and n = 3 for all other groups; mean ± SD; \**P* = 0.012 by *Welch’s t* test). Uracil-free salmon sperm DNA, pretreated with UNG Δ84, was used as a negative control for background dU levels (dashed line). (**C**) Sperm DNA duplex sequencing using uracil-readable Q5U (left panel) or standard Q5 DNA polymerase (right panel). APOBEC-associated C-to-T events in TCW motifs were quantified after normalization for sequencing depth (n = 2 per group; WT levels indicated by dashed line). (**D**) Difference in APOBEC-associated duplex-confirmed C-to-T events between Q5U and Q5 duplex sequencing conditions (Q5U minus Q5) from panel C.

Mass spectrometry revealed that total dU levels in the sperm DNA from A3B-expressing males are nearly 10-fold higher than those in WT sperm (**Figure 3B**). In contrast, total dU levels in sperm from *Ung* knockout males were only approximately 2-fold higher than those in WT animals, in agreement with prior reports.^25,38^ Interestingly, dU levels in the sperm DNA of A3B-expressing, *Ung*-deficient males were not significantly different from those in animals expressing A3B alone. Together, these results indicate that Ung is not significantly counteracting A3B-catalyzed deamination events during sperm development (*i.e.*, the time between when A3B-catalyzed DNA C-to-U deamination events occur and when sperm DNA was prepared for total dU quantification).

Next, a polymerase-selective Universal Duplex Sequencing (UDSeq) approach was used to independently assess APOBEC-associated uracil lesions in sperm DNA. In comparison to mass spectrometry, which quantifies all DNA uracils regardless of sequence context, our duplex sequencing analysis focuses on C-to-T events in APOBEC-preferred TCA and TCT motifs. This strategy relies on sequencing the same DNA specimen with two related high-fidelity enzymes: the Q5 DNA polymerase that stalls at template dU and the variant Q5U DNA polymerase that reads dU.^39,40^ Whereas fixed C-to-T mutations are expected to be recovered by both polymerases, an excess of duplex-confirmed C-to-T events recovered with Q5U provides an operational measure of uracil-dependent mutation-equivalent events. These events are distinct from unresolved U:G lesions, which would generally manifest as single-strand discrepancies rather than duplex-confirmed substitutions.

The Q5U reactions yielded a marked increase in APOBEC-associated duplex-confirmed C-to-T events per haploid sperm genomes in A3B-expressing animals compared to WT animals (**Figure 3C**, left panel). This equates to nearly 40-fold higher levels of APOBEC-associated duplex-confirmed C-to-T events recovered with Q5U in sperm from A3B-expressing animals. This large increase in Q5U-associated events was similar in A3B-expressing animals lacking *Ung*, consistent with the mass spectrometry data above, indicating a dominant sperm DNA dU contribution from A3B, modest contributions from other mechanisms, and minimal counteraction by uracil base excision repair during sperm development. In contrast, duplex sequencing of the same sperm DNA specimens using the standard Q5 polymerase yielded very few APOBEC signature C-to-T mutations, even in samples from A3B-expressing animals (**Figure 3C**, right panel). An average of only 13 APOBEC signature mutations was detected in sperm DNA from A3B-expressing mice, and 79 mutations in A3B-expressing *Ung*-null animals. These values are substantially lower than those detected by Q5U sequencing, indicating a substantial proportion of the APOBEC-associated duplex sequencing signal originates from uracil-containing DNA molecules rather than fixed C-to-T mutations. A plot of the subtracted values of APOBEC signature mutations between Q5U and Q5 duplex sequencing conditions indicates a nearly 100-fold difference due to A3B (**Figure 3D**).

Both mass spectrometry and duplex DNA sequencing indicate that human A3B causes a widespread accumulation of DNA uracil lesions during spermatogenesis. However, the two approaches measure distinct molecular quantities. Mass spectrometry quantifies total dU abundance irrespective of sequence context, whereas the difference between Q5U and Q5 duplex sequencing quantifies uracil-dependent mutation-equivalent events in APOBEC-preferred trinucleotide motifs within the callable portion of the genome.

### DNA breaks in sperm from human A3B-expressing males

The mass spectrometry and DNA sequencing data indicated that Ung expressed in male spermiogenesis has a modest (but not negligible) role in excising dU lesions inflicted by A3B. If uracil excision occurs in developing sperm, then downstream BER processing would be expected to generate strand-break intermediates. To test for increased DNA breakage, alkaline COMET assays were done with individual sperm from WT and A3B expressing animals. Sperm from A3B males showed a nearly 2-fold average increase in COMET tail moment over WT sperm (**Figure 4A**). This modestly elevated level of DNA breaks is consistent with a low level of ongoing uracil base excision repair during sperm development.

**Figure 4.**
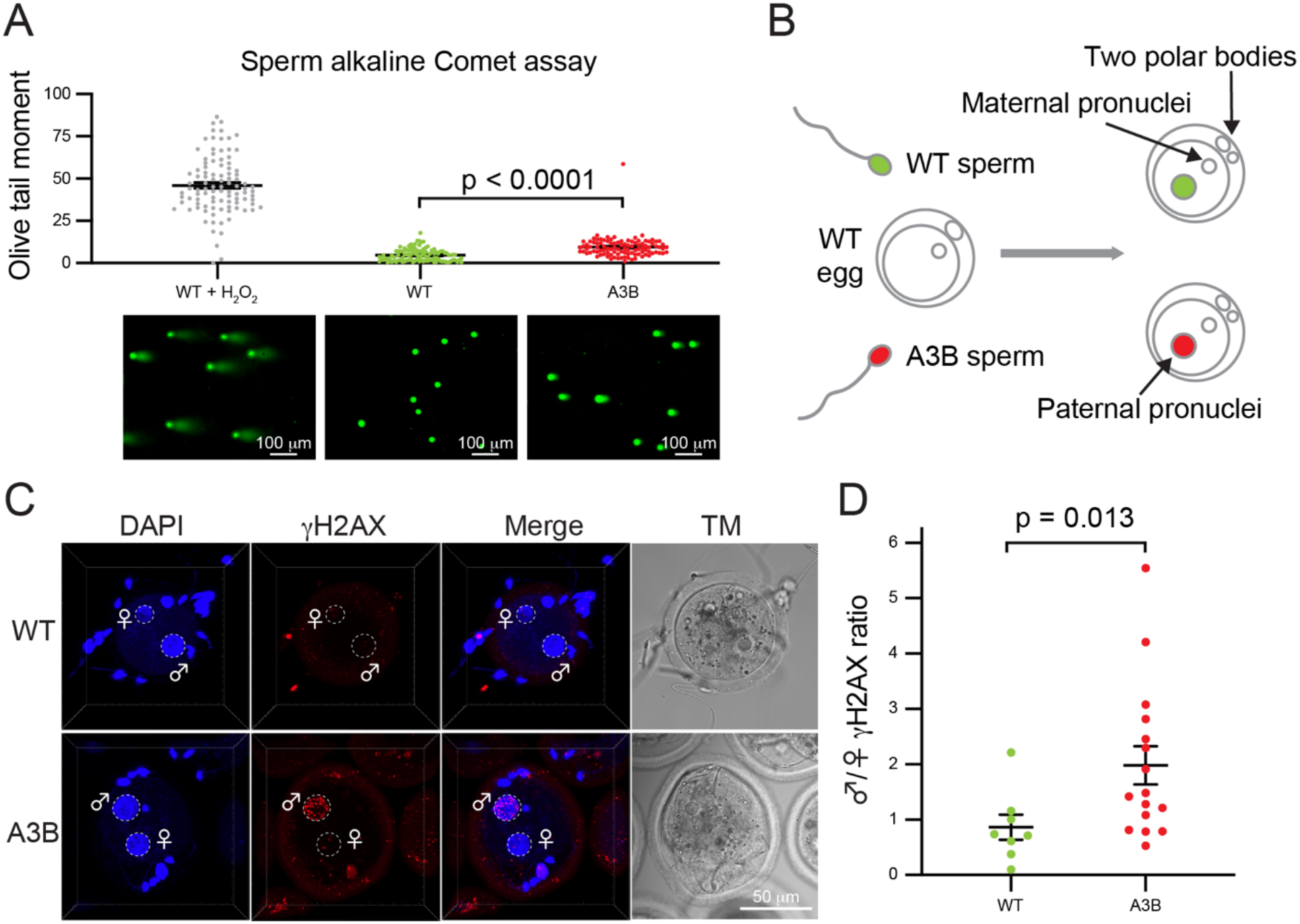
Evidence for DNA breaks in sperm from human A3B-expressing males. (**A**) Alkaline Comet assay analysis of sperm DNA damage for the indicated genotypes. Each data point is the Olive tail moment for a single sperm (n = 100 sperm per condition; mean ± SEM; \*\*\*\**P* < 0.0001 by *Mann–Whitney* test). Representative Comet images are shown below each group (scale = 100 μm). (**B**) IVF schematic of sperm from WT or human A3B-expressing males fertilizing a WT oocyte. After fertilization, the paternal and maternal pronuclei can be distinguished based on pronuclear size and distance from the polar body, with paternal pronuclei being larger and farther from the polar body. (**C**) Representative immunofluorescence images of 1-cell embryos stained with DAPI (blue) and γ-H2AX (red). Brightfield images are shown in the right column. Paternal and maternal pronuclei are indicated by ♂ and ♀, respectively (scale = 50 μm). TM, transmission electron microscope. (**D**) Quantification of the γ-H2AX intensity ratio between paternal and maternal pronuclei in individual 1-cell embryos (WT, n = 8 embryos; A3B, n = 16 embryos; mean ± SEM; \**P* = 0.013 by *Mann–Whitney* test).

Although there is no obvious defect in sperm number or morphology [**Figure 1C, E**, and Durfee *et al*.^26^], we next stained *in vitro* fertilization (IVF)-derived embryos for phosphorylated histone H2AX (*i.e*., γ-H2AX) to assess DNA damage and DNA damage signaling at the earliest stages of embryonic development. IVF was done using sperm from A3B expressing males and eggs from WT females (**Figure 4B**), and the resulting embryos were subjected to γ-H2AX staining and IF microscopy at 1, 2, and 4 cell stages. Consistent with recent reports,^41^ γ-H2AX levels are evident at all early stages of embryonic development regardless of the A3B status of the sire (**Figure S1**). However, a detailed analysis of 1-cell embryos 6 h post-insemination revealed a striking increase in γ-H2AX signal in the paternal pronucleus compared to the maternal pronucleus (**Figure 4C** and proposed journal cover image). 3D videos of WT and A3B-derived 1-cell embryos further illustrate the elevated γ-H2AX signal in the paternal pronucleus (representative examples in **Movie S1** and **Movie S2**). To quantify this strong phenotype, γ-H2AX intensity in the paternal pronucleus was normalized to that in the maternal pronucleus for each fertilized embryo (**Figure 4D**). In WT-derived embryos, the paternal-to-maternal pronuclear γ-H2AX ratio was close to 1, indicating comparable DNA damage levels between the two pronuclei. In contrast, embryos fertilized with sperm from A3B-expressing males showed an average 2-fold increase in this ratio, with some embryos showing as much as 5-fold more paternal pronuclear γ-H2AX.

### Ung ablation rescues A3B-induced infertility and early embryonic arrest

To determine whether uracil base excision repair contributes to A3B-induced male infertility, crosses were performed to generate A3B-expressing animals with and without uracil DNA glycosylase (Ung). The previously described *Ung* knockout allele has a neomycin-polyadenylation cassette inserted into the locus, which disrupts the *Ung* coding sequence and prevents the production of functional Ung protein (**Figure 5A**).^25^ *Ung* proficiency or deficiency was confirmed by allele-specific PCR assays (**Method Details**), as well as by incubation of testis protein extracts with a U-containing oligonucleotide (**Figure 5B**). Ung-proficient testis extracts efficiently converted the uracil-containing substrate to the expected product, whereas extracts from *Ung^−/−^* testes lacked detectable DNA uracil excision activity (**Figure 5B**).

**Figure 5.**
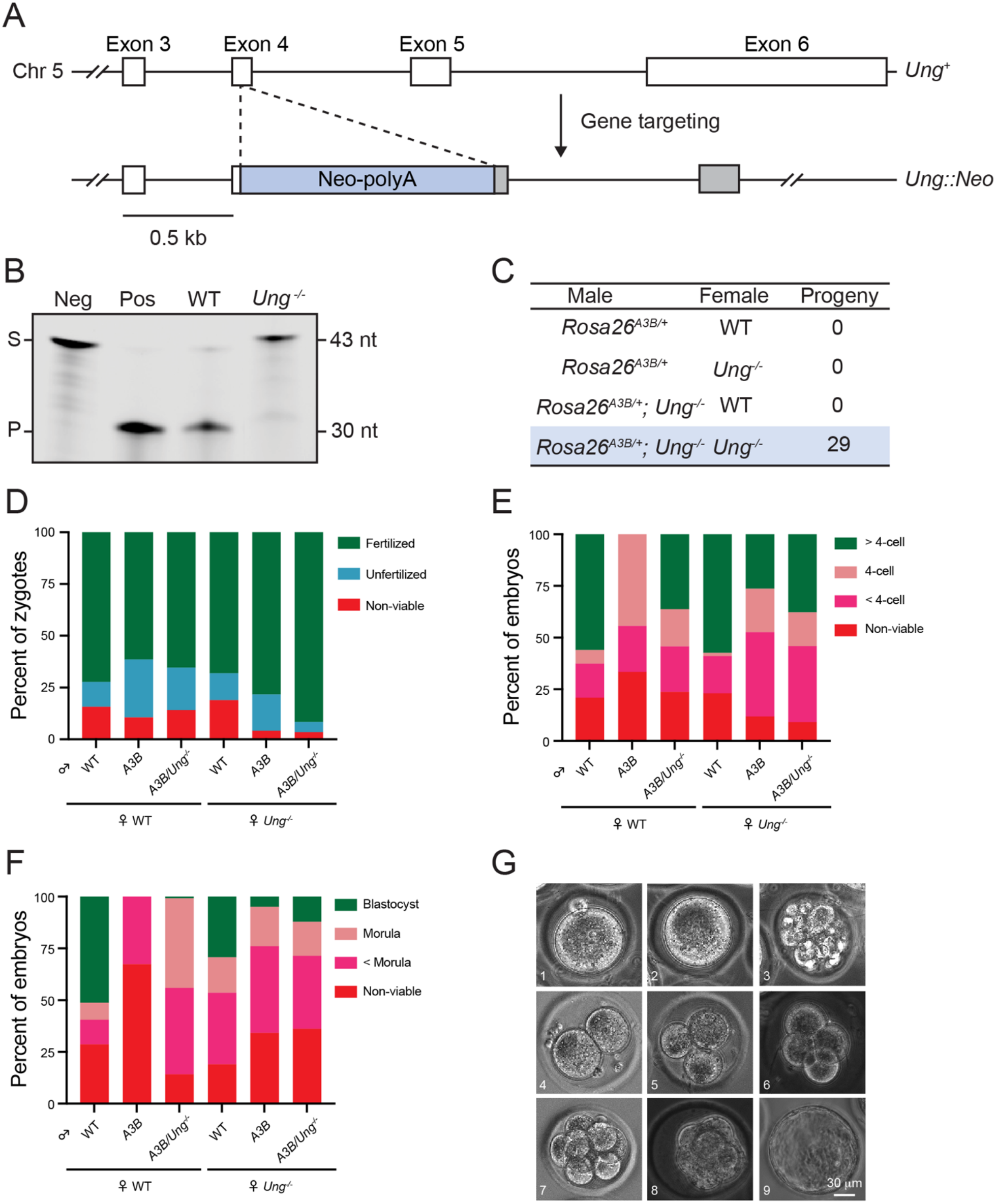
Complete loss of Ung rescues A3B-induced infertility and early embryonic arrest. (**A**) Schematic of the Ung-targeting strategy. A Neo-poly(A) cassette inserted into exon 4 terminates Ung translation ^25^. Only the relevant portion of the *Ung* locus is shown (scale = 0.5 kb). (**B**) Ung activity assay using testis protein extracts from the indicated genotypes. Cleavage of the uracil-containing substrate (S) generated the product (P). HED buffer incubated with substrate served as a negative control, and 1U *E. coli* Ung with substrate served as a positive control. (**C**) Observed progeny numbers from the indicated C57BL/6J crosses between human A3B-expressing and *Ung^−/−^* mice. Data are from 10 litters generated by 6 breeder pairs per indicated cross. (**D**, **E** and **F**) Proportion of embryos at the indicated developmental stages 6, 72, and 96 h after *in vitro* insemination. Sperm from one male per paternal genotype was used to fertilize oocytes collected from multiple females, with 69-144 embryos evaluated per condition. (**G**) Representative brightfield images of embryos at the indicated developmental stages. (1) Fertilized zygote with two pronuclei, indicating successful fertilization; (2) unfertilized oocyte; (3) nonviable embryo with fragmented cellular debris; (4) 2-cell embryo; (5) 3-cell embryo; (6) 4-cell embryo; (7) 8-cell embryo; (8) morula; and (9) blastocyst (scale = 30 μm).

We next asked whether the loss of Ung might restore fertility in A3B-expressing males. As above, A3B-expressing males produced no viable offspring when mated with WT females (**Figure 5C**). Infertility also persisted when A3B-expressing males were crossed with *Ung^−/−^* females, and when A3B/*Ung^−/−^* males were crossed with WT females (**Figure 5C**). However, a striking recovery of viable progeny occurred when both parents lacked *Ung*, with A3B/*Ung^−/−^* sires generating offspring only when mated with *Ung^−/−^* dams (**Figure 5C**). Notably, although fertility was restored in this DNA repair deficient setting, reproductive output was relatively low. A3B/*Ung^−/−^* males and *Ung^−/−^* females breeder pairs required much longer than the expected 21-day gestation interval to produce litters (1.5 to 3 months), consistent with reduced reproductive efficiency and/or embryo loss. In addition, litter sizes were consistently small, usually ranging from 1 to 3 pups per litter, compared with the typical 5 to 11 pups per litter for C57BL/6J animals. These findings indicate that Ung activity from either parent is sufficient to confer embryonic lethality. The complete absence of Ung during both gametogenesis and early embryo development is therefore required to partially restore the reproductive capacity of A3B-expressing males.

Next, additional IVF experiments were done to ask whether fertilization itself is impaired and to determine the developmental stage of embryonic arrest. IVF was done using sperm and oocytes from defined parental genotypes, and microscopy was used to monitor fertilization and embryo development over time. Fertilization was assessed 6 hours after insemination by the presence of two pronuclei and a second polar body. Across the different crosses, fertilization rates remained broadly comparable, and embryos derived from A3B-expressing males were able to develop into viable zygotes (**Figure 5D**). Although modest differences in the proportions of unfertilized and non-viable oocytes were observed among groups, A3B expression in sires did not seem to affect fertilization.

In contrast, marked genotype-dependent differences emerged very early in embryonic development. By 72 hours after fertilization, embryos generated from A3B-expressing males crossed with WT females showed a strong developmental block at the 4-cell stage, with significantly fewer embryos progressing beyond this point compared with WT controls (**Figure 5E**). This developmental block occurs shortly after the major wave of murine ZGA.^42,43^ Loss of *Ung* in only one parent partially improved developmental outcomes but did not fully restore progression. Embryos from A3B/*Ung^−/−^* males crossed with WT females and embryos from A3B males crossed with *Ung^−/−^* females showed some improvement relative to A3B × WT crosses (**Figure 5E**). By 96 hours after fertilization, most embryos from WT crosses progressed to morula or blastocyst stages, whereas embryos derived from A3B-expressing males crossed with WT females remained predominantly non-viable or arrested before morula formation (**Figure 5F**).

Complete loss of Ung in both parents substantially improved developmental progression, allowing a fraction of embryos from A3B/*Ung^−/−^* males and *Ung^−/−^* females to reach morula and blastocyst stages (**Figure 5F**). However, this rescue was incomplete, as blastocyst formation remained reduced compared with WT controls in IVF experiments. Embryos from A3B/*Ung^−/−^* males crossed with WT females and embryos from A3B males crossed with *Ung^−/−^* females either arrested at morula stage or developed to blastocyst stages (**Figure 5F**). Notably, although a small fraction of embryos from A3B males crossed with *Ung^−/−^* females developed to blastocyst stage, there are no pups born from this breeder combination in SPF housing. Representative images illustrating the morphological criteria used for staging, including zygote, cleavage-stage embryos, morula, blastocyst, and non-viable embryos, are shown in **Figure 5G**. Together, these results demonstrate that A3B-induced male infertility is not due to failed fertilization but instead results from a post-fertilization developmental arrest during early embryogenesis, most prominently around the 2- to 4-cell stage.

### APOBEC signature mutations in rescued progeny

As a complete loss of Ung restores fertility of A3B-expressing males, whole genome sequencing (WGS) was performed on representative animals to determine the impact of A3B on the murine genome. Tail DNA from an A3B/*Ung^−/−^* sire, two *Ung^−/−^* dams, and five *Ung^−/−^* progeny (including one that had also inherited the human *A3B* minigene from its father) was subjected to WGS and analyzed for single base substitution mutations (cross schematic, left side of **Figure 6**).

**Figure 6.**
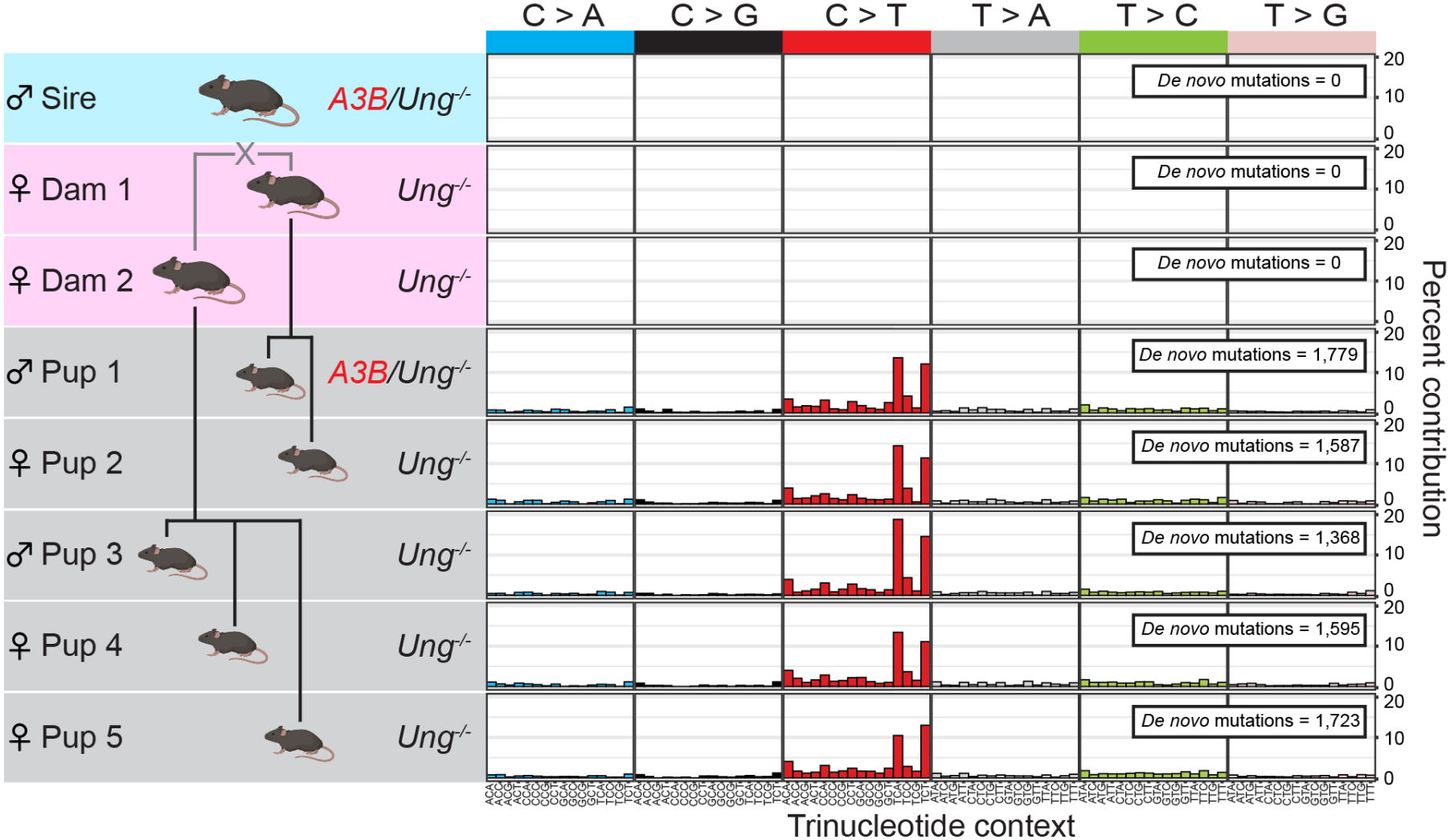
Progeny from fertility-rescued crosses exhibit high APOBEC mutation loads. Breeding strategy and trinucleotide mutation spectra of progeny from the indicated crosses. The cross design is shown on the left, with mouse genotypes indicated beside each animal. Two crosses involving one *A3B/Ung^−/−^* sire and two *Ung^−/−^* dams yielded 5 pups. Trinucleotide spectra of *de novo* mutations identified in each group, using the parental genomes as the background for variant filtering, are shown on the right, with the total number of *de novo* mutations indicated for each animal.

WGS revealed a prominent enrichment of C-to-T mutations in all five pups from these two different rescue crosses (trinucleotide mutations profiles, right side of **Figure 6**). Moreover, the majority of these C-to-T mutations occurred in A3B-preferred TCA and TCT motifs. In contrast, the total background mutation spectra of the sire and dams did not show a prominent APOBEC-associated enrichment (**Figure S2**). Mutational-signature analysis further identified the APOBEC-associated SBS2 signature among the *de novo* mutations in all five progeny, including those that did not inherit the human *A3B* transgene (**Figure S3A, B**). These results are consistent with A3B-catalyzed C-to-U deamination events arising during sperm development, persisting through sperm production until early embryogenesis, and subsequently becoming fixed as APOBEC-signature C-to-T single-base substitution mutations in developing progeny.

## DISCUSSION

Human A3B-expressing C57BL/6J mice exhibit accelerated cancer development, tumor heterogeneity, and evidence for metastases.^26^ Human A3B-expressing males, but not females, are also completely sterile.^26^ Here, this infertility phenotype is confirmed in C57BL/6J mice and extended to FVB/N animals. As both testes and sperm appear completely normal, a molecular explanation was sought for this dramatic male-specific infertility phenotype. Sperm from A3B-expressing males exhibited markedly increased DNA uracil levels as measured by mass spectrometry, with complementary evidence from polymerase-selective duplex sequencing. Sperm from A3B-expressing males also shows modestly elevated levels of DNA breakage, as judged by slightly increased COMET signals. Following IVF, the paternal pronucleus also manifests elevated γ-H2AX staining indicative of elevated DNA breakage and DNA damage signaling. The most dramatic phenotype, however, is a restoration of fertility by preventing uracil base excision repair through paternal and maternal *Ung* deficiency. Embryonic rescue through *Ung* inactivation is a completely unexpected phenotype because *UNG2*-knockout was previously shown to be synthetically lethal with A3B activity in human cell lines.^44^ In contrast, our results here combine to indicate that the male-specific infertility observed in human A3B-expressing mice is due to sperm DNA hyperuracilation, which through Ung “repair” activity triggers sufficient levels of DNA breakage to trigger the arrest early embryo development.

Studies here provide insights into both male and female germ cell DNA repair. First, we show that *Ung*-deficiency is required in both the male and the female to partly rescue embryonic development and produce viable progeny (**Figure 5A-C**). Second, carefully timed IVF experiments are used to show that either *Ung*-deficiency in the sire or the dam can extend the developmental stage of embryos fertilized with hyperuracilated sperm (**Figure 5D-G**). We interpret this to mean that some paternal Ung protein is carried over from the sperm to the fertilized embryo, but the majority of embryonic Ung is likely to be derived from the oocyte. Taken together with the fact that sperm show a modestly elevated alkaline COMET signal (likely due to paternal Ung-mediated creation of abasic sites; **Figure 4A**) and fertilized embryos manifest a strong DNA damage response (γ-H2AX, **Figure 4B-D**), we are confident that the underlying molecular mechanism provides significant insights into the uracil repair functionality of both male germ cells and early embryonic development. The selective accumulation of γ-H2AX foci in the male pronucleus immediately following IVF provides a particularly striking manifestation of the underlying molecular mechanism (**Figure 4C** and see candidate cover photo).

Male and female germ cells differ substantially in their developmental trajectories, chromatin organization, and DNA repair capacity. In males, spermatogenesis occurs continuously after puberty, and terminally differentiated sperm possess highly compacted chromatin and limited intrinsic DNA repair capacity.^19,20^ In contrast, oocytes retain DNA repair machinery and maternally stored factors that support genome maintenance and early embryonic development.^21,22^ These maternal factors may also contribute to the processing of paternal DNA lesions following fertilization. However, the extent to which these differences influence the accumulation or processing of A3B-induced uracil lesions remains unclear. As A3B expressing females show normal reproductive capabilities and fertility over >40 generations in our laboratory, we hypothesize that during female germ cell development human A3B may be less active, the DNA may be less accessible, and/or uracil base excision repair activity may be sufficiently high to faithfully remove and repair uracil lesions prior to oocyte fertilization.

Another major conclusion from our studies is that genomic DNA uracils and the resulting C-to-T single base substitution mutations appear less detrimental to embryonic development than the DNA damage and signaling that occurs downstream of A3B through an Ung-dependent mechanism. This is best evidenced by the thousands of APOBEC signature C-to-T mutations that become immortalized in the surviving progeny from A3B/*Ung^-/-^* and *Ung^-/-^* crosses (**Figure 6**). This shows that embryonic lethality is not strictly due to high DNA uracil levels. We therefore propose that early embryonic lethality results from downstream processing of Ung-generated abasic sites, including DNA cleavage by Ape1. During rapid early embryonic DNA replication and cell division, such repair intermediates may be too abundant and/or persist long enough to cause replication-fork arrest and/or double-strand break formation. Elevated γ-H2AX staining in the paternal pronucleus in 1-cell embryos, after fertilization but before nuclear fusion, suggests that DNA breakage and damage signaling might be exceptionally early events (see candidate cover image). It is also notable that paternal *Ung* proficiency is sufficient to prevent fertility rescue even when the female oocyte is *Ung*-null, indicating that Ung expression from the paternally inherited allele following zygotic genome activation contributes to deleterious uracil excision intermediates, ultimately leading to DNA damage and infertility.

Taken together, our studies reveal a distinctive form of DNA repair-driven infertility that is male-specific and manifests at the earliest stage of development after fertilization. Other DNA repair-associated infertilities have been reported including deficiencies in *Pms2*, *Dmc1*, *Brca1*, and *Brca2*.^45–47^ However, most of these DNA repair protein defects manifest in males as hypomorphic testes and lower levels of functional sperm production. Interestingly, a subset of human infertilities is male-specific and also manifests during IVF as an early developmental arrest phenotype, rarely reaching the blastocyst stage required for implantation.^48–50^ Our studies therefore suggest that elevated sperm DNA uracil levels could be a contributing factor in human infertility and that this could arise through direction action of A3B or one of the eight other active DNA deaminases in humans, or to related mechanisms such as naturally occurring or therapeutically induced imbalances in nucleotide metabolism (*e.g*., 5-fluorodeoxyuridine, 5-FdU, in cancer therapy). Our studies also raise a cautionary note for the field of precision medicine because APOBEC-Cas9 (cytosine base editing, CBE) complexes are being developed as therapies for a wide variety of genetic diseases.^6^

### Limitations of the study

One limitation of this study is that this is a model murine system in which human *A3B* is expressed from a heterologous CAG promoter *in vivo*. Therefore, this gene is not regulated normally and the resulting germline deamination burden may exceed that occurring under physiological or pathological conditions in humans. Nevertheless, these findings with human A3B expression in mice raise the intriguing possibility that elevated sperm DNA uracil levels could contribute to a subset of otherwise unexplained male-factor infertility in humans, a hypothesis that will require dedicated investigation with appropriate cohorts.

## RESOURCE AVAILABILITY

### Lead contact

Requests for further information and resources should be directed to and will be fulfilled by the lead contact, Reuben Harris.

### Materials availability

The C57BL/6J *Rosa26::CAG-LSL-A3Bi* and *Rosa26::CAG-LSL-A3Bi-E255A* mice are available from Jackson Laboratory (Jax #038176 and #038177, respectively) following completion of an appropriate MTA. The *FVB/N Rosa26::CAG-LSL-A3Bi* and *Rosa26::CAG-LSL-A3Bi-E255A* are in the process of being deposited, and Jax catalog numbers and MTA information will be available shortly. *Ung*-deficient animals were generated previously^25^ and are available upon request to Dr. Hilde Nilsen.

### Data and code availability

#### Section 1: Data

- Universal duplex sequencing data generated using Q5 and Q5U polymerases have been deposited in the NCBI Sequence Read Archive under accession number PRJNA1262723 and are publicly available as of the date of publication.
- Whole genome Illumina sequencing data have been deposited at NCBI Gene Expression Omnibus as GSE356619 and are publicly available on the date of publication.

#### Section 2: Code

- This paper does not report original code. The computational pipeline used for duplex sequencing analysis, DupCaller, is publicly available at https://github.com/AlexandrovLab/DupCaller.

#### Section 3: Additional information

- Any additional information required to reanalyze the data reported in this paper is available from the lead contact upon request.

## ACKNOWLEDGMENTS

We thank members of the Harris and Alexandrov labs for thoughtful discussions. We are also grateful to Zhao Lai at the UT Health San Antonio Genome Sequencing Facility for assistance with DNA library preparation and short-read Illumina sequencing and also to the South Texas Research Histology Laboratory for help with mouse specimen processing, and the Core Optical Imaging Facility and Damian Lozano for assistance with image generation and analysis.

Research in the Harris lab is supported by NCI P01-CA234228, NCI P50-CA247749, and a Recruitment of Established Investigators Award from the Cancer Prevention and Research Institute of Texas (CPRIT RR220053). C.D. was supported in part by a CPRIT Research Training Award (RP 170345). R.S.H. is an Investigator of the Howard Hughes Medical Institute, a CPRIT Scholar, and the Ewing Halsell President’s Council Distinguished Chair at University of Texas Health San Antonio. The UT Health San Antonio Genome Sequencing Facility is supported by NCI P30-CA054174 (Mays Cancer Center at UT Health San Antonio) and NIH Shared Instrument grant S10-OD030311 (S10 grant to NovaSeq 6000 System), and CPRIT Core Facility Award (RP220662). The Zeiss LSM 980 confocal with Airyscan2 was funded by NIH S10 grant 1S10OD036297-01. The Optical Imaging Facility is supported by UT Health San Antonio and NIH-NCI P30 CA54174.

Research in the Nilsen lab is supported by the Research Council of Norway through its Centers of Excellence scheme, project number 332713. Research in the Alexandrov lab is supported by the U.S. National Institutes of Health grants R01ES032547, R01ES036931, R01CA269919, R01CA296974, P01CA281819, and U01CA290479, as well as by a Packard Fellowship for Science and Engineering and the UC San Diego Sanford Stem Cell Institute. The computational analyses reported in this manuscript utilized the Triton Shared Computing Cluster at the San Diego Supercomputer Center of UC San Diego. The funders had no role in study design, data collection and analysis, decision to publish, or preparation of the manuscript.

## AUTHOR CONTRIBUTIONS

Conceptualization, Y.W. and R.S.H.; methodology, Y.W., C.D., S.P.N., J.P., X.L., Y.Z., Y.-H.T.L., A.L., Q.S., E.M.A., C.B.V., E.B.D., M.A.C., L.B.A. and A.J.Y.; Investigation, Y.W. and S.P.N.; writing – original draft, Y.W. and R.S.H.; writing – review & editing, Y.W., R.S.H. and L.B.A.; funding acquisition, R.S.H. and L.B.A.; resources, H.L.N.; supervision, R.S.H. and L.B.A.

## DECLARATION OF GENERATIVE AI AND AI-ASSISTED TECHNOLOGIES IN THE WRITING PROCESS

Generative AI and AI-assisted technologies were not used in the writing process.

## SUPPLEMENTAL INFORMATION

Supplemental methods, **Movies S1-S2** and **Figures S1-S3**.

## FIGURES AND LEGENDS

Please see the follow pages for **Figures 1-6** and the corresponding legends.

