## Supplemental Methods for "Sperm DNA deamination and uracil base excision trigger early embryonic lethality in mice"

### STAR★METHODS

#### *EXPERIMENTAL MODEL AND STUDY PARTICIPANT DETAILS*

##### Mice

C57BL/6J *Rosa26::CAG-LSL-A3Bi* and *Rosa26::CAG-LSL-A3Bi-E255A* mice have been described[26] and deposited in Jackson Laboratory (Jax #038176 and #038177, respectively). These animals were crossed with B6.C-Tg(CMV-cre)1Cgn/J mice (Jax #006054) to excise the transcriptional STOP cassette. Subsequent crosses with WT C57BL/6J animals yielded the experimental cohorts described here, including WT littermates as controls. *Ung*-deficient animals were provided by the Nilsen lab[25] and bred at UT Health San Antonio. The FVB/N *Rosa26::CAG-LSL-A3Bi* and *Rosa26::CAG-LSL-A3Bi-E255A* mice were created more recently and used for virus restriction studies.[28] Here, these FVB/N animals were crossed with *β-actin::Cre* mice (FVB/N-$Tmem163^{Tg(ACTB-cre)2Mrt}$/J; Strain: #003376) to excise the transcriptional STOP cassette. C57BL/6J and FVB/N animals were used in the initial experiments to confirm that the observed A3B-dependent infertility phenotype was reproducible and not specific to a single mouse strain (**Fig. 1** and **Fig. 2**). All subsequent experiments were performed with C57BL/6J animals. All mice were housed in specific pathogen-free conditions at 22°C under a standard 12 h light/dark cycle, fed standard laboratory chow, and handled in accordance with the UT Health San Antonio Institutional Animal Care and Use Committee (IACUC protocol 20220053AR).

#### *METHOD DETAILS*

##### Immunohistochemistry staining

Immunohistochemistry staining was performed as previously described.[26,57,58] Murine testes were collected and fixed in 10% buffered formalin solution. Formalin-fixed paraffin-embedded tissues were sectioned into 4 µm slices and mounted on positively charged adhesive slides. Slides were baked at 65°C for 20 min to remove paraffin and rehydrated with 3 consecutive CitriSolv washes (Decon Labs) for 5 min each followed by decreasing graded alcohols, followed by a final 5 min wash in running water. Epitope retrieval was performed with the Reveal Decloaker (BioCare Medical) by steaming for 35 min with a subsequent 30 min off the steamer. Then, slides were washed for 5 min with running water followed by Tris-buffered saline with 0.1% Tween 20 (TBST) for 5 min. To suppress endogenous peroxidase activity, the slides were soaked in 3% $H_2O_2$ diluted in TBST for 10 min, followed by a 5 min wash in running water. A 15 min soak in Background Sniper (BioCare Medical) was used to block nonspecific binding, with an immediate successive overnight incubation with primary antibody diluted with 10% Sniper in TBST at 4°C. Primary antibodies used for detection were the in-house-generated α-A3B/A/G 5210-87-13[56] at a 1:350 dilution. Following overnight incubation with primary antibody, samples were washed with TBST for 5 min, then incubated for 30 min with Novolink Polymer (Leica Biosystems). This was developed by application of the Novolink DAB substrate kit (Leica Biosystems) for 5 min, then it was rinsed in water for 5 min, and counterstained for 10 min using Mayer’s hematoxylin solution (Electron Microscopy Sciences). These were rinsed in tap water for 10 min then dehydrated in graded alcohols and CitriSolv, and cover-slipped with Permount mounting media (Thermo Fisher Scientific).

##### Immunofluorescent microscopy of tissue

Similar to the immunohistochemistry staining, murine testes were collected, fixed in 10% buffered formalin solution, embedded in paraffin, sectioned into 4 µm slices, and mounted on positively charged adhesive slides. Tissue sections were baked at 65°C for 20 min, deparaffinized in xylene, and rehydrated through graded ethanol washes followed by running tap water. Antigen retrieval was performed by steaming slides for 35 min in Reveal Decloaker antigen retrieval buffer (BioCare Medical), followed by cooling to room temperature, rinsing in running tap water, and washing in Tris-buffered saline with 0.1% Tween 20 (TBST). Endogenous peroxidase activity was quenched using BLOXALL Endogenous Blocking Solution for 10 min, followed by washes in running tap water and TBST. Sections were permeabilized with 0.25% Triton X-100 for 15 min, washed in TBST, and blocked with 5% BSA for 20 min at room temperature.

Primary antibodies were diluted with 5% BSA in TBST and incubated overnight at 4°C. Primary antibodies used included rabbit anti-A3B/A/G 5210-87-13 at 1:350 and mouse anti-SCP3 Alexa Fluor 594 (Santa Cruz Biotechnology) at 1:50. The following day, slides were washed twice in TBST and incubated with Novolink Polymer (Leica Biosystems) for 30 min at room temperature. After washing, fluorescent signal was developed using TSA Vivid fluorophore diluted 1:1500 in TSA buffer for 30 min at room temperature. Slides were washed twice in TBST and mounted with DAPI-containing mounting medium.

#### Sperm DNA extraction

Sperm DNA was isolated using a modified protocol based on a previously published method for mammalian sperm DNA purification.[59] Briefly, collected epididymis were opened in PBS and incubation at 37°C and 5% $CO_2$ to allow mature sperm to swim out. Sperm were then washed and centrifuged to form the pellet. Sperm pellets were lysed in 450 µL Buffer RLT (Qiagen) supplemented with 50 µL Bond-Breaker TCEP Solution (final concentration 50 mM). Stainless steel beads (0.1 g, 0.2 mm diameter) were added to each sample, and mechanical disruption was performed using a Disruptor Genie for 5 min. DNA was subsequently purified using the AllPrep DNA/RNA Mini Kit (Qiagen) according to the manufacturer’s instructions. Briefly, lysates were loaded onto AllPrep DNA spin columns, washed sequentially with Buffer AW1 and Buffer AW2, and DNA was eluted three times with prewarmed Buffer EB (70°C) for a final elution volume of 150 µL.

#### Comet assays

Sperm DNA damage was assessed using alkaline or neutral comet assays. Briefly, epididymides were dissected from euthanized male mice and incubated in 1 mL PBS at 37°C for 30 min to release sperm. Sperm cells were counted and diluted to $1.0 \times 10^5$ cells/mL in PBS. Where indicated, cells were treated with 0.100 M $H_2O_2$ for 1 h at 37°C. For each sample, 25 µL sperm suspension was mixed with 50 µL molten agarose at 37°C, and 30 µL of the mixture was immediately applied to each well of a CometSlide. Slides were coverslipped and placed at 4°C in the dark to facilitate agarose solidification. For the alkaline comet assay, slides were incubated sequentially in lysis solution 1 (0.8 M Tris-Base, 800 mM DTT, 1% SDS, pH 7.5) for 30 min and lysis solution 2 (0.4 M Tris–Base, 50 mM EDTA, 2 M NaCl, 400 mM DTT, pH 7.5) for 30 min at room temperature, washed in TBE buffer for 10 min, and then immersed in alkaline solution at 4°C for 2.5 min. Electrophoresis was performed in alkaline buffer at 1 V/cm for 7 min. Slides were then neutralized for 5 min, dehydrated through 70%, 90%, and 100% ethanol for 2 min each, and dried horizontally at 37°C. For the neutral comet assay, slides were incubated sequentially in lysis solution 1, lysis solution 2, and SDS solution for 30 min each at room temperature. Slides were then washed in TBE buffer for 10 min and electrophoresed in TBE buffer at 1 V/cm for 7 min. Following electrophoresis, slides were briefly rinsed in 0.9% NaCl, neutralized for 5 min, dehydrated through an ethanol series, and dried horizontally at 37°C. DNA was stained with SYBR Gold for 30 min at room temperature, briefly rinsed with water, dried completely at 37°C, and imaged by epifluorescence microscopy.

#### *In vitro* fertilization

Mouse IVF was performed using standard procedures adapted from the CARD IVF protocol. Female mice (8–12 weeks old) were superovulated by intraperitoneal injection of 7.5 IU pregnant mare serum gonadotropin (PMSG) (Bioworld 22060640-2), followed 48–52 h later by 7.5 IU human chorionic gonadotropin (hCG) (Sigma-Aldrich CG5-1VL). Approximately 15–17 h after hCG injection, cumulus–oocyte complexes (COCs) were collected from the ampullae of excised oviducts and transferred into CARD MEDIUM (Cosmo Bio KYD-003-EX-X10) under mineral oil (Sigma-Aldrich M8410-1L). For sperm collection, cauda epididymides from mature male mice (3–6 months old) were dissected and placed into FERTIUP (Cosmo Bio KYD-002-05-EX-X25) preincubation medium. The epididymides were incised to release spermatozoa, and sperm suspensions were capacitated for 60 min at 37°C in 5% $CO_2$. Approximately 5 µL of capacitated sperm suspension was added to the fertilization drops containing COCs. Following insemination, oocytes were incubated at 37°C in 5% $CO_2$ and washed 3x with mHTF medium (Cosmo Bio KYD-008-02-EX-X25) 3 h later. Fertilization was assessed by pronuclear formation 6 h after insemination and subsequent embryo cleavage. Embryos were cultured in CARD KSOM medium (Cosmo Bio KYD-011-EX-2)[60] and monitored for developmental progression to the indicated stages by imaging and quantification of embryo numbers at each developmental stage. For immunofluorescence analyses, embryos were collected and fixed at the indicated developmental stages for subsequent staining procedures.

#### Embryo immunofluorescence microscopy

Embryos collected at the indicated developmental stages were fixed in 4% paraformaldehyde in PBS containing 0.1% Triton X-100 for 30 min at room temperature. Fixed embryos were washed three times in PBS containing 0.1% Triton X-100, permeabilized in PBS containing 0.5% Triton X-100 for 45 min, and blocked in PBS containing 0.1% Triton X-100 and 2% BSA for 45 min at room temperature. Embryos were then incubated with primary antibodies diluted in blocking buffer overnight at 4°C. The following day, embryos were washed four times in PBS containing 0.1% Triton X-100 and incubated with secondary antibodies diluted in blocking buffer for 2 h at room temperature protected from light. Embryos were washed three times, stained with DAPI for 30 min at room temperature, washed again, and transferred to PBS for imaging. Embryos were mounted in PBS under mineral oil in an 8-well imaging chamber. Images were acquired using a Zeiss LSM 980 confocal microscope with a 40x water immersion objective. Zen Blue (Zeiss) and ImageJ software (National Institutes of Health) were used for data analyses under the same processing parameters. Imaris (Oxford Instruments) was used to generate 3D videos of embryos.

#### Ung activity assays

Mouse testes were collected and homogenized on ice in HED lysis buffer (25 mM HEPES, 25 mM EDTA, 10% glycerol, 1 mM DTT, and 1× protease inhibitor cocktail tablet [cOmplete, Roche, 04693132001]) using a glass homogenizer. Tissue lysates were incubated on ice for 20–30 min with occasional mixing and then centrifuged at 16,000 × g for 15 min at 4°C to remove insoluble debris. Soluble protein was collected from the supernatant of lysates, quantified by Bradford assay (Thermo Fisher Scientific, 23200). A total of 75 µg total protein was then co-incubated with 800 nM 5’-ATTATTATTATTUGAATGGATTTATTTATTTATTTATTTATTT-FAM oligo at 37°C for 10 mins. Equal volume of HED buffer co-incubated with oligo was used as a negative control, and 1U Uracil DNA glycosylase (New England Biolabs, NEB, M0280) co-incubation was used as positive control. Following incubation, samples were supplemented with 100 mM NaOH and heated at 98°C for 10 min to induce cleavage at abasic sites. Reaction products were separated by 15% TBE-urea PAGE and imaged using an Odyssey Classic scanner (LI-COR).

#### DNA sequencing and analysis

Sequencing data generated in this study included duplex sequencing of genomic DNA samples using Q5 and Q5U polymerase and whole-genome Illumina sequencing of offspring genomic DNA. Raw sequencing reads were processed using established duplex sequencing pipelines to generate high-confidence consensus sequences and identify somatic and germline variants. Duplex sequence analysis was performed as described recently.[51] For each sperm DNA sample, a single UMI-tagged, adapter-ligated library was split into two aliquots before indexing PCR. One aliquot was amplified using NEBNext Ultra II Q5 Master Mix (M0544L), and the other using NEBNext Q5U Master Mix (M0597L). Somatic mutations were identified using DupCaller (https://github.com/AlexandrovLab/DupCaller). Duplex-confirmed C-to-T substitutions in TCA and TCT sequence contexts were quantified per haploid genome, and the difference between Q5U and Q5 was calculated for each sample. For offspring whole-genome Illumina sequencing, paired raw reads were trimmed with Trimmomatic v0.40-rc1 [52] and then mapped to the mouse reference genome mm10 using BWA v0.7.17-r1188.[53] Single nucleotide variants (SNVs) were called relative to the matched parental tissues individually using Mutect2 module of GATK v4.2.6.1[54] after removing PCR duplicates by MarkDuplicates module of GATK v4.2.6.1 and realigning around indels using RealignerTargetCreator and the IndelRealigner module of GATK3 v3.8-1-0-gf15c1c3ef. Candidate mutations were further filtered by at least 5 reads supporting the mutation, a minimum of 10 reads at each variant site, and a variant allele frequency over 0.05. The trinucleotide profiling and COSMIC mutational signatures were plotted by MutationalPatterns v 3.10.0.[55] APOBEC-associated mutations were defined as C-to-T substitutions occurring within TCW sequence motifs (where W = A or T). Mutation burdens and mutational spectra were compared across experimental groups as described in the Results section.

#### ***QUANTIFICATION AND STATISTICAL ANALYSIS***

Statistical analyses were performed as indicated in the corresponding figure legends. Data are presented as mean ± standard deviation (SD) or mean ± standard error of the mean (SEM), as specified for each experiment. Differences in sperm genomic uracil levels measured by mass spectrometry were evaluated using *Welch’s t*-test (**Figure 3B**). Differences in sperm DNA damage, quantified by Olive tail moment in alkaline comet assays, and paternal-to-maternal pronuclear $\gamma$H2AX fluorescence intensity ratios were assessed using the *Mann-Whitney* test (**Figure 4A and 4D**). Fertilization efficiency and embryonic developmental progression were presented as descriptive proportions at 6, 72, and 96 h after insemination (**Figure 5D-5F**). For these experiments, sperm from a single male per paternal genotype was used to fertilize oocytes collected from multiple females, with 69-144 embryos evaluated per condition. Statistical tests, and measures of variability are indicated in the corresponding figure legends.

#### ***ADDITIONAL RESOURCES***

None
