## Supplementary material for "Sperm DNA deamination and uracil base excision trigger early embryonic lethality in mice": Figures S1, S2, and S3

*Correspondence: rsh@uthscsa.edu


**This PDF file includes:**

Figures S1, S2, and S3

Legends for Movies S1 to S2

**Other supporting materials for this manuscript include the following:**

Movies S1 to S2

| No. of embryos | 8 | 23 | 8 | 16 | 30 | 8 |
| --- | --- | --- | --- | --- | --- | --- |
| No. of cells analyzed | 8 | 46 | 32 | 16 | 60 | 32 |

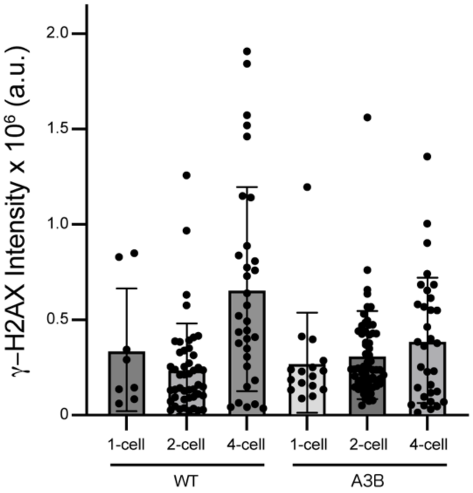


**Figure S1. Quantification of γ-H2AX integrated intensity in individual cells from WT and A3B embryos at 1-cell, 2-cell and 4-cell stages.**

Each dot represents one cell. The numbers of embryos and cells analyzed for each group are indicated above the graph. Data are presented as mean ± SD.

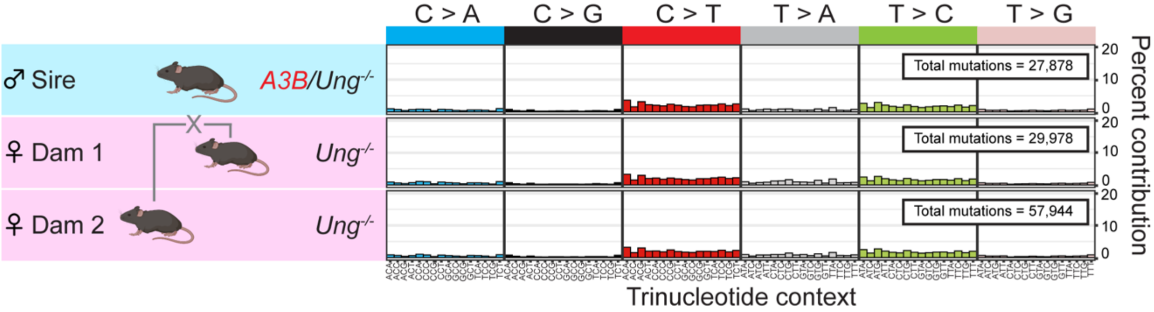


**Figure S2. Background single base substitution mutations in the parental mice.**

Trinucleotide mutation spectra are shown for the *A3B/Ung*$^{-/-}$ sire and the two *Ung*$^{-/-}$ dams used in the crosses presented in Figure 6, with the total number of mutations indicated for each animal.

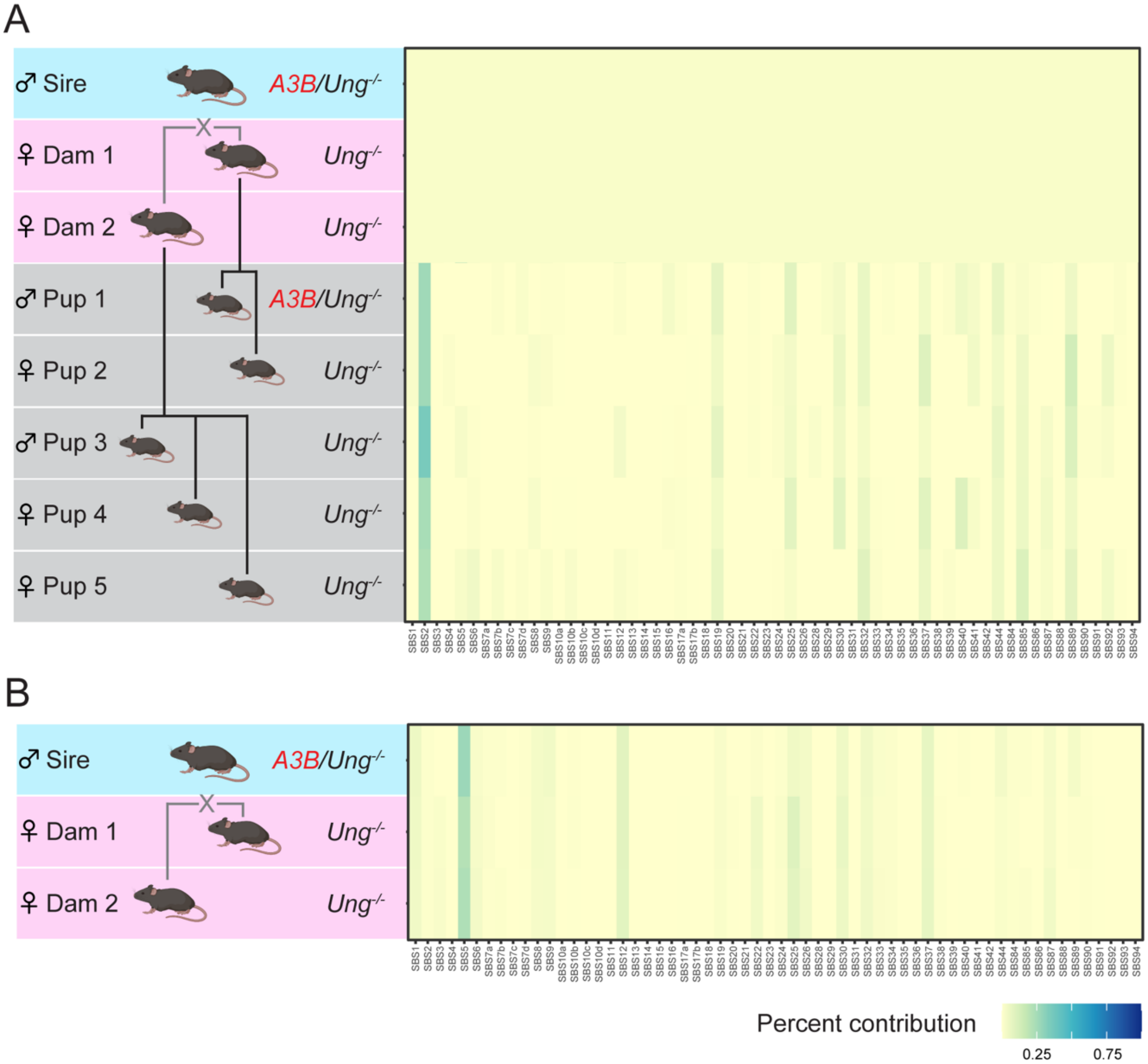


**Figure S3. Mutational signatures in progeny and parental mice from fertility-rescued crosses.**

(**A**) Heatmap showing the percent contribution of single-base substitution signatures among *de novo* mutations in the five progeny from the crosses presented in Figure 6, using the parental genomes as the background for variant filtering. SBS2, the canonical APOBEC-associated signature characterized by C-to-T mutations in TCA and TCT motifs, was detected in all progenies, including animals that did not inherit the human A3B transgene.

(**B**) Heatmap showing the percent contribution of single-base substitution signatures among total mutations detected in the *A3B*/$Ung^{-/-}$ sire and the two $Ung^{-/-}$ dams. Columns represent single base substation signatures and rows represent individual animals.

**Movie S1 (separate file).** Three-dimensional reconstruction of a representative WT-derived 1-cell embryo 6 h after insemination. $\gamma$-H2AX immunofluorescence (red) and DNA staining (blue) show comparable DNA damage signals between the paternal and maternal pronuclei.

**Movie S2 (separate file).** Three-dimensional reconstruction of a representative A3B-derived 1-cell embryo 6 h after insemination. $\gamma$-H2AX immunofluorescence (red) and DNA staining (blue) reveal elevated DNA damage in the paternal pronucleus relative to the maternal pronucleus.
